# Convergent microbial solutions to the independent evolution of herbivory

**DOI:** 10.64898/2026.12.17.774743

**Authors:** Xin Liu, Yu-Xuan Feng, Jia-Qing Lei, Gong Chen, Jia-Hui Hai, Jia-Qi Wen, Jin-Xin Wang, Lin-Feng Li

## Abstract

Herbivory has evolved independently across the animal tree of life, yet how gut microbiomes facilitated this dietary transition remains unclear. Here, we analyzed 212,256 metagenome-assembled genomes from 94 animal hosts, encompassing major herbivorous lineages and representative carnivores and omnivores. Despite high differences in microbial biomass and taxonomic composition, gut microbiomes of herbivorous hosts converged in their repertoires of carbohydrate-active enzymes associated with plant-fiber degradation. This broad functional convergence, however, concealed substantial variation in cellulolytic potential. In particular, cellulose-degrading efficiency was associated with a small subset of cellulases whose distributions are structured by host ecological and physiological traits. Biochemical characterization of recombinant cellulases revealed substantial differences in their catalytic performance. Comparative evolutionary analyses further identified horizontal gene transfer and protein-domain recombination as important processes contributing to cellulase diversification across microbial lineages. Our findings reveal functional convergence of taxonomically distinct gut microbiomes as a recurrent microbial solution to herbivory across animal lineages.

## INTRODUCTION

Herbivores, as primary consumers of trophic food webs, are pivotal to maintain energy flow, nutrient cycling and ecosystem functioning^1–3^. Transitions to herbivory have occurred independently across phylogenetically distinct animal phyla, usually accompanied by the acquisition of commensal gut microbiota^4,5^. The herbivorous hosts provide nutrients, anaerobic habitat and physical protection, while the gut microbiota expands the host’s metabolic capacity by degrading inaccessible dietary substrates^6,7^. This host–gut microbiota mutualism not only enables the degradation of otherwise recalcitrant plant biomass, but also contributed to host energy acquisition and the cycling of carbon through food webs^8,9^.

Carbohydrate metabolism is a cornerstone of the host–microbe symbiosis, with crucial roles for both microbial ecology and host physiology^6,10^. Gut microbiota encode an extensive array of carbohydrate-active enzymes (CAZymes) that enable the degradation of indigestible dietary carbohydrates, such as dietary fiber, plant polysaccharides, and resistant starch^6^. This CAZyme-mediated carbohydrate metabolism not only supplies primary energy and carbon source for microbial growth and niche colonization, but also acts as a metabolic bridge for host’s dietary intake and systemic physiology^11^. CAZymes are modular enzymes that comprise of the glycoside hydrolases (GHs), glycosyltransferases (GTs), polysaccharide lyases (PLs), carbohydrate esterases (CEs) and auxiliary activity (AA) enzymes, together with non-catalytic carbohydrate-binding modules (CBMs)^12^. Enzymes of the GH family catalyze the hydrolysis of the glycosidic linkage of glycosides, leading to the digestion of polysaccharides into oligosaccharides and monosaccharides^6,13^. Cellulolytic enzymes are a collective term of the hydrolytic and oxidative enzymes that catalyze the cleavage of β-1,4-glycosidic bonds in cellulose^14^. Functional classification based on the mode of action and substrate specificity divide cellulases of the GH family into three major classes, namely endo-β-1,4-glucanase (EG), cellobiohydrolase (CBH) (also known as exo-β-1,4-glucanase), and β-glucosidase (BG)^15^.

Cellulolytic enzymes have heterogeneous evolutionary origins in different microorganisms^16,17^. It is widely accepted that cellulase gene families originated primarily in bacteria and were subsequently transferred into fungi and cellulolytic invertebrates (e.g., termites, longhorn beetles and earthworms) through horizontal gene transfers (HGTs)^16,18,19^. The evolution and diversification of cellulolytic enzymes in microorganisms have driven the widespread capacity to degrade plant polysaccharides in soil and litter layers^20^. In contrast, the co-evolution of herbivores and commensal microbes further expand the plant biomass utilization^21,22^. In termites and other herbivory insects, the degradation of plant cellulose involves a dual digestive system that consists of both the endogenous and exogenous cellulases secreted respectively by host and symbiotic microbiota^19,23^. In most vertebrate herbivores, however, cellulose degradation within the gastrointestinal tract mainly relies on symbiotic gut microbiota^24^. In particular, the evolution of the rumen endows ruminant herbivores with a highly complex gut microbial community that encodes a full complement of cellulolytic enzymes to catalyze efficient cellulose degradation^25^. Yet, a growing body of functional metagenomic studies on symbiotic microbial communities has accelerated the discovery of novel cellulases and underlying catalytic mechanisms^26–31^. It remains unclear whether independently transitions to herbivory were accompanied by repeated recruitment of taxonomically distinct but functionally convergent gut microbiomes.

In this study, we present a large-scale metagenomic analysis of 212,256 metagenome-assembled genomes (MAGs) that obtained from 94 animal hosts spanning major phyla of herbivores, together with representative carnivores and omnivores. Our cross-host comparisons reveal that repeated transitions to herbivory were associated with independent gains and losses of gut microbes, resulting in host-specific variation in microbial composition and biomass. Despite this taxonomic divergence, gut microbiota of herbivorous hosts converged on similar repertoires of microbiota-derived CAZymes. However, the distribution and relative abundance of cellulolytic CAZymes were shaped by host captivity status, diet, ecological habitat, evolutionary history and ruminant physiology. In particular, the combined action of horizontal gene transfer events and functional domain recombination has not only driven the diversification of cellulolytic system in symbiotic microbiota, but also contributed to the symbiotic co-adaptation of host–gut microbiota. Our study demonstrates that the symbiosis of host–gut microbiota has evolved repeatedly across phylogenetically distinct herbivores phyla by the recruitment of taxonomically divergent but functionally convergent microbiota. The extensive repertoire of microbial-encoded cellulases provide valuable resources for future cellulose degradation applications in support of food security.

## RESULTS

### Independent transitions to herbivory by convergent recruitment of distinct symbiotic microbiota

Our metagenome analyses include 212,256 MAGs obtained from the gastrointestinal microbiota of 94 phylogenetically distinct animal hosts, encompassing phyla of Mollusca (n=5), Arthropoda (n=9), Echinodermata (n=1), and Chordata (n=79) (**Figure 1a** and **Supplementary Table 1**). For these gastrointestinal microbes, sequence similarity-based taxonomic classification assign 212,250 (99.99% of the total) and 212,237 (99.99%) MAGs to 42 phyla and 592 families, respectively (**Figure 1b**, **Supplementary Figure 1** and **Supplementary Table 2**). Members of the Bacteroidaceae (phylum Bacteroidota), Lachnospiraceae and Aristaeellaceae (both phylum Bacillota) are ubiquitously identified across nearly all herbivore hosts, with the first two families consistently exhibiting high relative abundances in ruminants. In contrast, members of the family Fusobacteriaceae are primarily identified in aquatic hosts, exemplified by the white-beaked dolphin, grey seal and flat periwinkle. Among these animal hosts, analyses on microbial distribution reveal that ruminant herbivores possess a significantly higher richness of gut microbes (Wilcoxon rank-sum test, *p* value < 0.001 at family level), while carnivores harbor a relatively reduced microbial diversity and load (Kruskal-Wallis test, *p* value < 0.01 at family level) (**Supplementary Table 2**). These results demonstrate that microbiomes across distinct animal hosts exhibit disparities not only in microbial biomass but also in species-level taxonomic composition.

**Figure 1.**
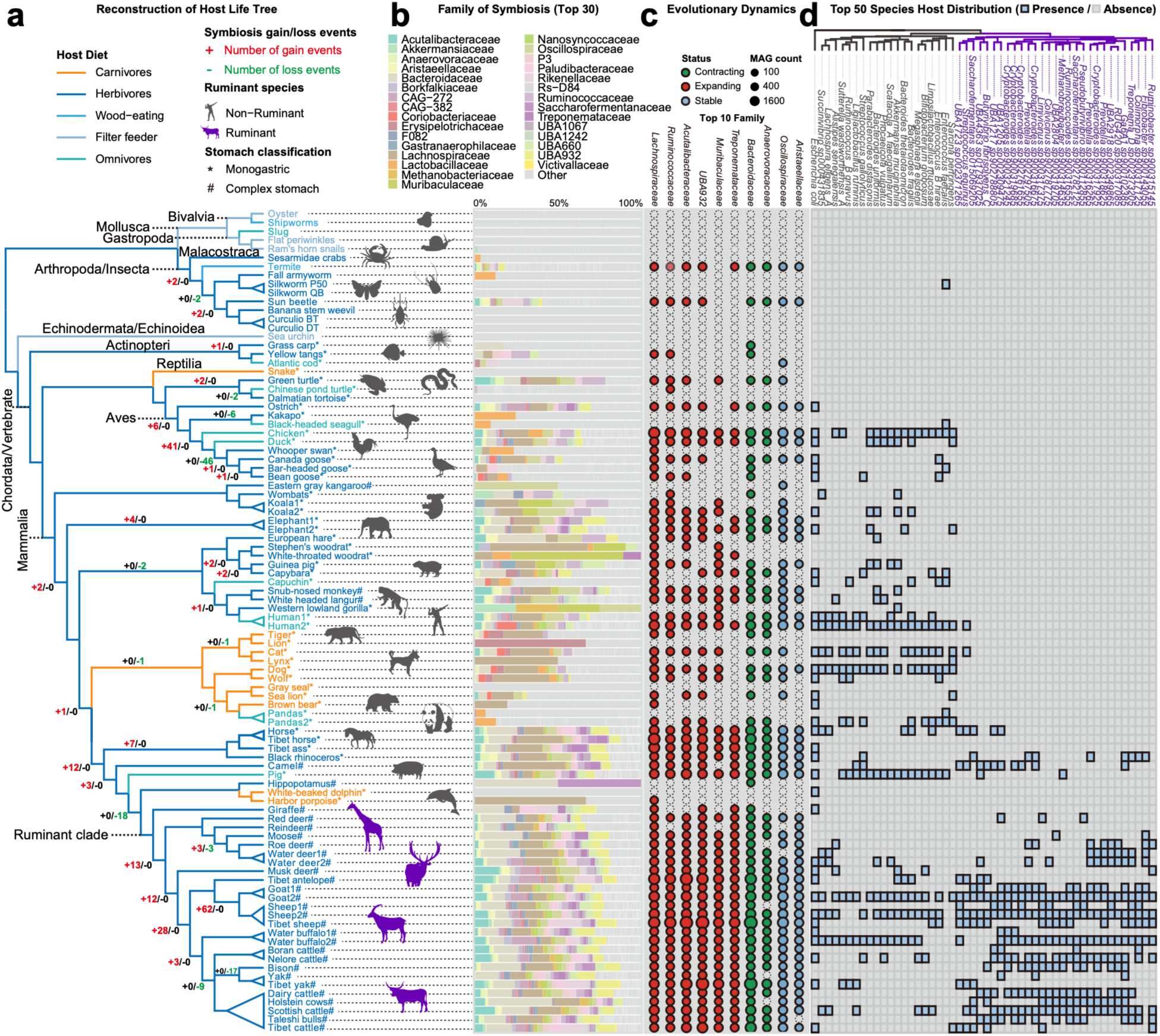
Cross-host metagenomic analyses revealed symbiotic co-adaptation of host and gastrointestinal microbiota. **(a)** Phylogenetic relationship of animal hosts and evolutionary dynamic of the gut microbiomes. Metagenomic datasets of the gastrointestinal microbiota were obtained from 94 animal hosts, including Mammalia (n = 63), Aves (n = 9), Reptilia (n = 4), Actinopteri (n = 3), Echinoidea (n = 1), Insecta (n = 8), Malacostraca (n = 1), Gastropoda (n = 3), and Bivalvia (n = 2). Branch colors indicate host dietary categories, while ruminant and non-ruminant lineages are distinguished by purple and grey colors. Ancestral state reconstruction was performed using an equal-rates model to simulate symbiotic microbial gain (+) and loss (-) events along host lineages, with nodes exhibiting gain (red) or loss (green) events annotated. **(b)** Taxonomic distribution of the top 30 most abundant microbial families across the 94 animal hosts. Proportions of the top 30 abundant microbial families are shown as different colors in the bar plot. All the other bacterial families are defined as “Other” (grey). **(c)** Evolutionary dynamics of the top 10 most abundant microbial families, including six expanded (red), two contracted (green) and two stable (blue) families. Circle sizes reflect the number of metagenome-assembled genomes (MAGs) in each family. Dashed circle indicates the absent of this microbial family in host species. **(d)** Distribution profiles of the top 50 most abundant microbial species or MAGs. The heatmap illustrates both generalist and specialist distribution patterns, with colors denoting ruminant (purple) and non-ruminant (grey) microbial clades, respectively. Blue and grey blocks represent present and absent of the microbial species in host species, respectively.

We next address how this high diversity of gastrointestinal microbes have evolved among different animal hosts. At the host species level, ancestral state reconstruction of host-associated symbiotic microbiota uncover large-scale dynamic shifts in symbiotic microbial communities, particularly the massive acquisition and loss of symbiotic microbes during the evolution of avian (e.g., chicken) and ruminant herbivores (**Figure 1a**, **Supplementary Figure 2** and **Supplementary Table 3**). In ruminants, for example, 121 gain and 29 loss events are identified in different ancestral nodes, respectively. However, very low or even none of these microbial families are expanded or contracted in carnivorous, omnivores and other invertebrate herbivores. In particular, the divergence of gut microbial communities between ruminant and non-ruminant hosts (mostly earlier than 100 million years ago) substantially predates the evolutionary origin of the rumen (∼26 million years ago), indicating that hosts recruited pre-existing symbiotic gut microbiota during the emergence of foregut fermentation. (**Supplementary Figure 3**).

At the gastrointestinal microbe level, the top ten most common microbial families tend to maintain similar expansion and contraction patterns across ruminant herbivores, whereas the exact numbers of MAGs vary among different ruminant hosts (**Figure 1c**, **Supplementary Figure 4** and **Supplementary Table 3**). In contrast, high evolutionary dynamic of the ten microbial families are observed in carnivorous (e.g., lion, white-beaked dolphin and snake), omnivores (e.g., oyster, duck and pig) and invertebrate herbivores (e.g., silkworm, sun beetle and grass carp). This symbiotic co-adaptation between host and gastrointestinal microbiota is also evident in the most common microbial species (or MAGs) (**Figure 1d**, **Supplementary Figure 5** and **Supplementary Table 4**). Among the top 50 MAGs, for example, the majority of the ruminant herbivores contain both the ruminant and non-ruminant microbial clades that comprise almost all of these MAGs (excepting *Enterococcus faecalis*). In contrast, non-ruminant vertebrate and invertebrate hosts are either predominantly colonized by MAGs of the non-ruminant microbial clade or completely lack all of these MAGs (excepting the silkworm P50), respectively. It is notable that wild carnivores (e.g., sea lion and wolf) and invertebrate herbivores (e.g., sun beetle) harbor similar microbial families with the ruminant herbivores (**Figure 1c** and **Supplementary Table 5**). Likewise, human-domesticated ruminants (e.g., water buffalo, sheep and goat) and other domestic animals (e.g., pig, cat, dog and chicken) share high proportion of MAGs with human’s gastrointestinal microbiota (**Figure 1d** and **Supplementary Table 5**). These findings indicate that independent gains and losses of symbiotic gut microbes underpin the host-specific diversification of microbial communities.

### Dynamic pattern of the microbial-derived CAZymes structured by host traits

CAZymes are key enzymes that mediate carbohydrate metabolism, forming the mechanistic basis of host–microbial symbiosis^6,10^. To this end, we address the dynamic patterns of the total CAZymes across all the 94 animal hosts. Alignment of the microbial genomes against CAZyme database characterize 17,674,275 active enzymes that contain carbohydrate-binding modules or functional domains (**Supplementary Figure 6** and **Supplementary Table 6**). Among these host species, the numbers of microbiota-derived CAZymes also exhibit high dynamic variations, with the ruminant (e.g., Tibet sheep and goat) and monogastric herbivores (e.g., horse and elephant) possessing relatively higher diversity compared to those of the invertebrate herbivores (e.g., silkworm and curculio) and carnivores (e.g., lion and snake) (Kruskal-Wallis test, *p* value < 0.0001) (**Figure 2a** and **Supplementary Table 7**). In addition, the domesticated animals (e.g., dog, duck and cat) harbor relatively higher diversity of microbial-derived CAZymes than those of their wild relatives (e.g., wolf, swan and lynx) (Wilcoxon rank-sum test, *p* value < 0.05). Furthermore, the sea mammals (e.g., gray seal, white beaked dolphin, and hippopotamus) also contain very low number of microbial-derived CAZymes (Kruskal-Wallis test, *p* value < 0.0001).

**Figure 2.**
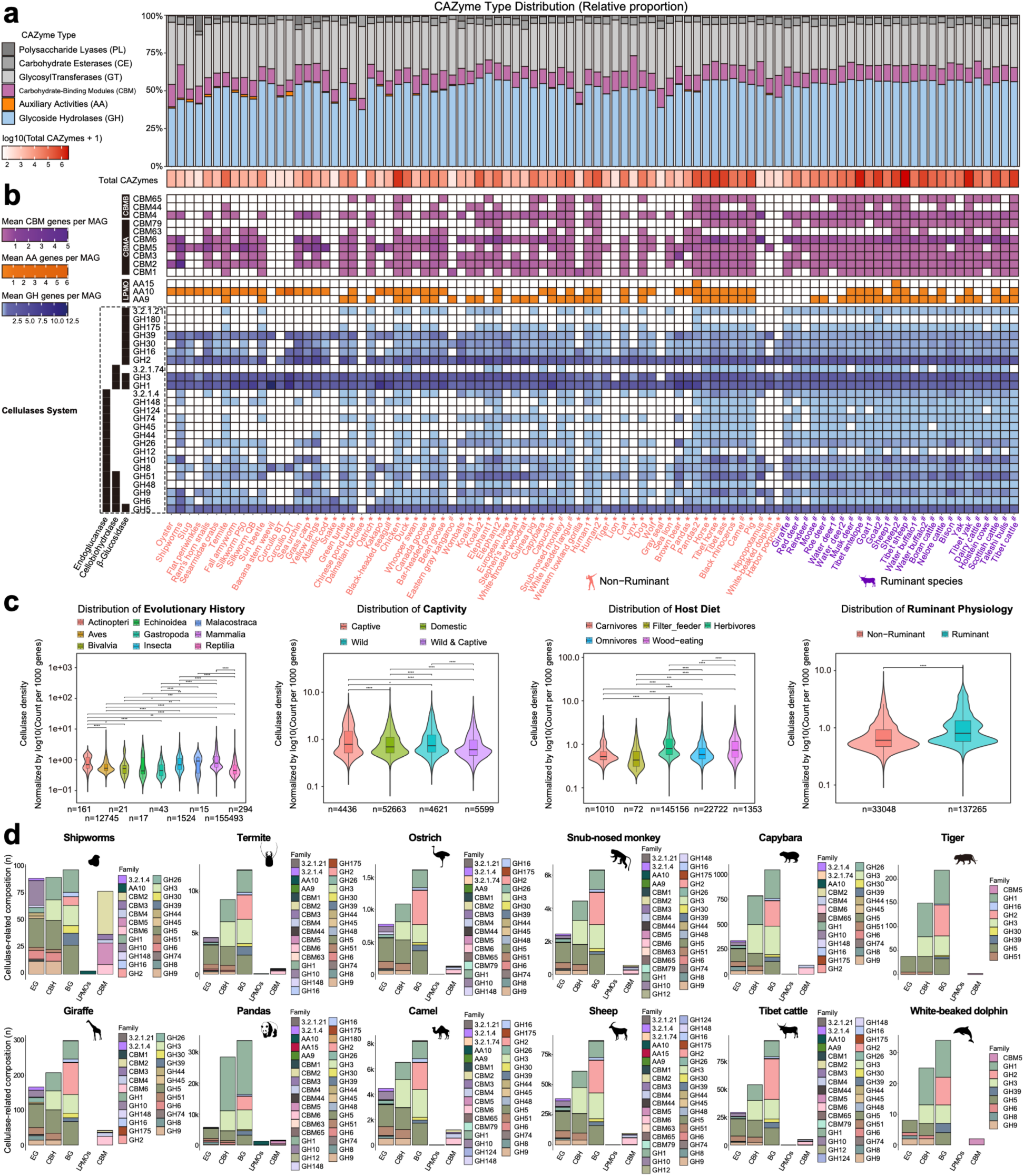
Dynamic patterns of the microbial-derived cellulolytic CAZymes across the 94 animal hosts. **(a)** Bar plot on the top indicates the proportions of the six CAZymes across the host species. The six CAZymes include Glycoside Hydrolases (GH), Carbohydrate Esterases (CE), Polysaccharide Lyases (PL), Glycosyltransferases (GT), Auxiliary Activities (AA), and Carbohydrate-Binding Modules (CBM). Bar plot at the bottom displays the total abundance of microbial-derived CAZymes identified in each host species. The exact numbers of CAZymes are shown in Supplementary Table 7. **(b)** Dynamic patterns of the microbial-derived cellulases of GH, AA and CBM identified in these host species. Gene counts for each family were weighted by MAG counts, with missing families left blank. Host order is consistent with Figure 1, with colors distinguishing ruminant (purple) from non-ruminant (orange) hosts. **(c)** Correlation between microbial cellulase diversity and host traits. Cellulase diversity is normalized by the per MAG per 1,000 genes and with a log10-transformed for visualization. Sample size (*n*_MAGs_) for each group is annotated each category at the bottom. Significance is evaluated using the Kruskal-Wallis test, followed by Dunn’s post-hoc test for pairwise comparisons (*, *p* < 0.05; **, *p* < 0.01; ***, *p* < 0.001; ****, *p* < 0.0001). In the box plots, the center line denotes the median, and the upper and lower bounds of the box represent the 75th and 25th percentiles, respectively. Violin plots show the underlying data distribution. **(d)** Composition landscape of the cellulolytic CAZymes across 12 representative animal hosts. These host species are selected according to their diet, evolutionary context, and ruminant physiology. Cellulase families that are unable to assign to EG, CBH and BG are stated repeatedly for all the three groups.

It is notable that convergent recruitment of the symbiotic microbiota toward carbohydrate degradation result in highly similar repertoires of the six major CAZyme classes across these animal hosts, with carbohydrate-binding modules (CBMs), glycoside hydrolases (GHs), and glycosyltransferases (GTs) accounting for the vast majority (86.25%–96.77%) of total CAZyme annotations (**Figure 2a** and **Supplementary Table 7**). Given that CBMs, GHs and auxiliary activities (AAs) are highly correlated to cellulose degradation, we further examined dynamic patterns of the three groups of cellulolytic CAZyme across all host species. Broadly consistent with the pattern of the total CAZymes detailed above, the ruminant herbivores (e.g., goat and bison) also contain high diversity of the three cellulolytic enzyme groups, particularly those of the four GH (GH1, GH2, GH3 and GH5), two AA (AA9 and AA10) and two CBM (CBM4 and CBM6) families (**Figure 2b** and **Supplementary Table 8**). In contrast, the carnivores (e.g., lion and tiger), sea mammals (e.g., gray seal and white beaked dolphin) and omnivores (e.g., human and pig) harbor relatively fewer cellulolytic CAZymes (Kruskal-Wallis test, *p* value < 0.05). This high dynamic pattern is also evident in each GH family where the diversity of cellulolytic CAZymes are highly correlated to host’s captivity status, diet, evolutionary history and ruminant physiology (**Figure 2c**, **Supplementary Figure 7** and **Supplementary Table 8**). However, lineage-specific deviations from the general pattern are also identified, with significantly elevated diversity of CBMs, GHs and AAs detected in brown bear, shipworm and Curculio Dt, respectively (**Figure 2b** and **Supplementary Table 8**).

The degradation of cellulose is a complex process that catalyzed by five types of functionally distinct cellulases, namely β-glucosidase (BG), endo-β-1,4-glucanase (EG), exo-β-1,4-glucanase (CBH), CBM and AA^15,32^. Similar to the above observations, high diversity of the four GH families (GH1, GH2, GH3 and GH5) result in elevated diversity of the BG, CBH and EG cellulases across all host species. However, the repertoires of distinct cellulase families display highly dynamic patterns across host species (**Figure 2d** and **Supplementary Table 8**). For example, high numbers of some specific EG (e.g., GH9 and GH10), BG (e.g., GH39) and CBM (e.g., CBM5) cellulases are commonly identified in three wood-eating hosts (shipworm, termite and panda). Collectively, these findings indicate that while independent transitions to herbivory drive taxonomic divergence of gut microbial communities, convergent recruitment toward shared carbohydrate-degrading functions yields similar categories of microbiota-derived CAZyme across these animal hosts. Nevertheless, the number of CAZyme within each family is shaped by a suite of host traits, including captivity status, diet, ecological habitat, evolutionary history, and ruminant physiology.

### Cellulose degradation capacity governed by a small subset of cellulases

Degradation efficiency of the cellulase system is collectively governed by the enzyme composition, relative abundance and catalytic activity in host’s gastrointestinal tract^33–35^. We then quantified the relative abundance (transcripts per million, TPM) for major cellulases within each host species (see in *Methods and Materials*). In ruminant herbivores, a general patter is that the four high diversity GH families (GH1, GH2, GH3 and GH5) (see in **Figure 2b**) also exhibit high relative abundance (the relative abundance of the four GH families compared to the total cellulases) in gastrointestinal microbiota (**Figure 3a** and **Supplementary Table 9**). However, notable exceptions are observed in some non-ruminant hosts, such as the extremely high relative abundance (almost 100% of the total cellulases) of the GH5 and GH3 cellulases in flat periwinkles and eastern gray kangaroo, respectively. Likewise, high relative abundance of the AA9 (54.27%) and CBM2 (77.58%) cellulases also identified in lowland gorilla and shipworm, respectively.

**Figure 3.**
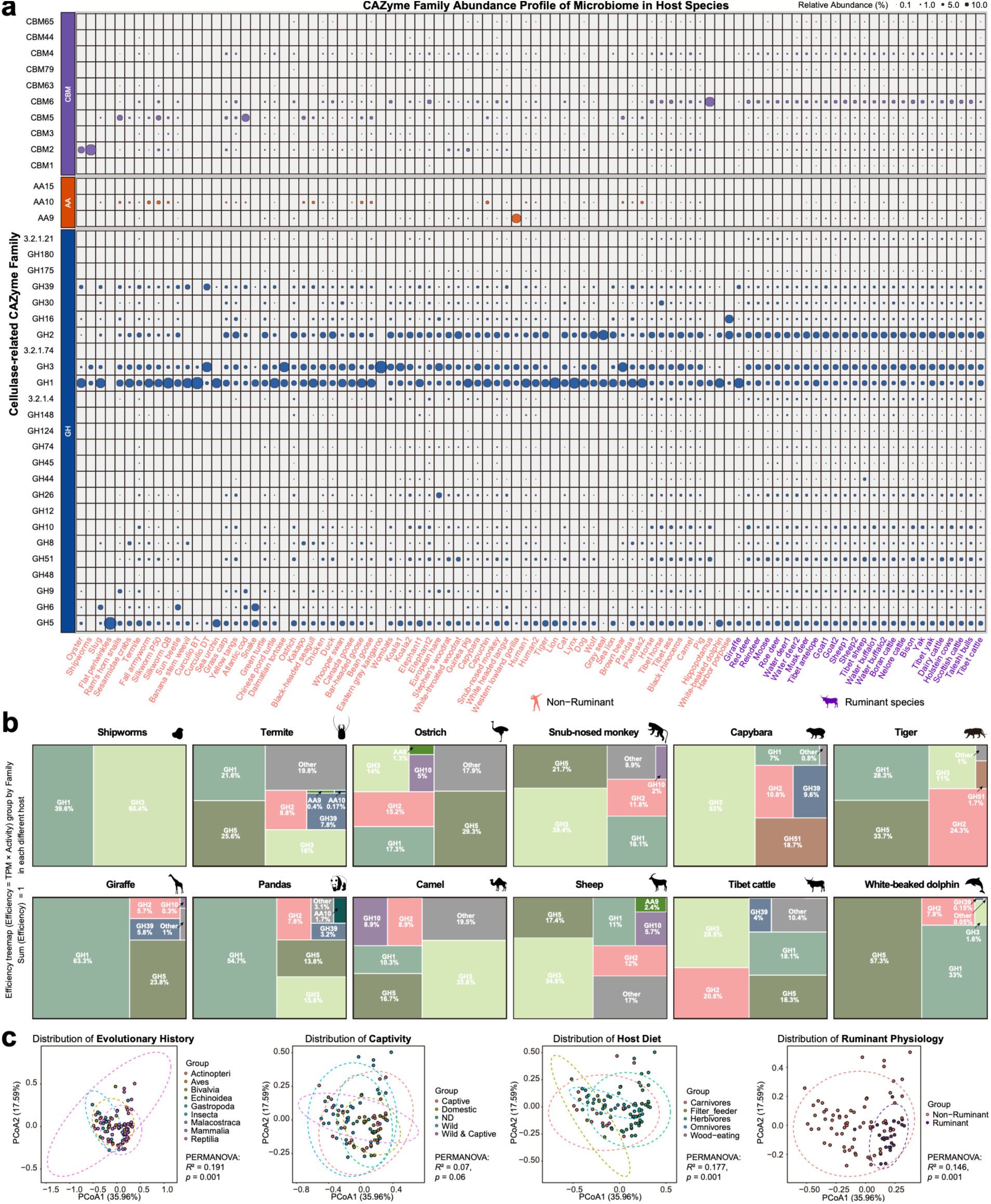
Relative abundance profiles and cellulose degradation capacity of the cellulolytic CAZymes across the 94 hosts. **(a)** Relative abundance profiles of the microbial cellulolytic CAZymes across the host species. Circle size represents the percentage of each cellulolytic CAZyme in the same host species. The order of host species at the bottom is the same as the Figure 2. **(b)** Percentages of degradation efficiency among different cellulolytic CAZymes in the 12 representative host species. A simplified efficiency assessment model integrating gene relative abundance and enzyme catalytic activity is applied to measure the degradation efficiency of each cellulolytic CAZyme. Standalone Carbohydrate-Binding Modules (CBMs) lacking catalytic activity were excluded from this estimation of degradation efficiency. Only the top five cellulolytic CAZymes are shown in the pie chart, all the other cellulolytic CAZymes are collectively termed as the other. **(c)** Principal Coordinates Analysis (PCoA) of all host species based on the relative abundance of all cellulolytic CAZymes. Permutational multivariate analysis of variance (PERMANOVA) was conducted to evaluate group differences (*p*) and effect size (*R*^2^), with confidence ellipses drawn at the 95% level.

We next assess if catalytic efficiency (*k*_cat_/*K*_m_) is also an important determinant of the cellulose degradation. Broadly consistent with the above observations, the four cellulase families (GH1, GH2, GH3, and GH5) dominate the gut microbial cellulolytic system with both the high relative abundance and strong catalytic activity (**Figure 3b**, **Supplementary Figure 8** and **Supplementary Table 10**). However, exceptional cases were observed in specific invertebrate and non-ruminant hosts whose cellulose degradation is dictated either by a few dominant (e.g., GH5 family in *Littorina obtusata* and GH3 family in eastern gray kangaroo) or low abundant (e.g., GH30 in Tibet horse) cellulases. In shipworm, for example, while one AA, five CBM and 17 GH families contain high diversity of cellulases in the gastrointestinal microbes, the cellulase system is dominated by three CAZyme families (GH1: 10.82%, GH3: 11.59%, and CBM2: 77.58%) (**Supplementary Table 9** and **10**). In particular, the cellulose degradation capacity is supposed to be governed by the cellulase of the GH3 family (60.4% of the total). Principal coordinates analysis (PCA) based on the cellulase composition, relative abundance and catalytic efficiency further reveal that host diet (17.7% of the total), evolutionary history (19.1%) and ruminant physiology (14.6%) significantly shaped the overall repertoire of microbiota-derived CAZymes among these animal hosts (**Figure 3c** and **Supplementary Table 11**). This quantitative data indicates that while cellulase system across different host species comprises similar categories of the CAZyme families, the degradation capacity of cellulose in gastrointestinal tract is governed by a small subset of cellulolytic enzymes that are highly correlated with the host traits.

### Experimental validation of cellulose-degrading activities and functional differences

The hydrolytic performance of the cellulase system is experimentally validated using 14 representative cellulases that identified from symbiotic microbes of three host species (termite, snub-nosed monkey and sheep). Cellulose hydrolysis assays using three-enzyme cocktails (EG, CBH, and BG) reveal substantial variation in catalytic performance among enzyme combinations, both across different host species and within individual host (**Figure 4** and **Supplementary Table 12**). In termite, for example, the six enzyme combinations exhibit dramatic differences in saccharification activity, potentially reflecting the higher cellulose-degrading activity of TCBH3 relative to TCBH1 and TCBH2. A similar pattern was also observed in sheep and snub-nosed monkey where different hydrolytic activity of the EG cellulases (SEG3N and MEG2) result in high variation in catalytic performance among different enzyme cocktails.

**Figure 4.**
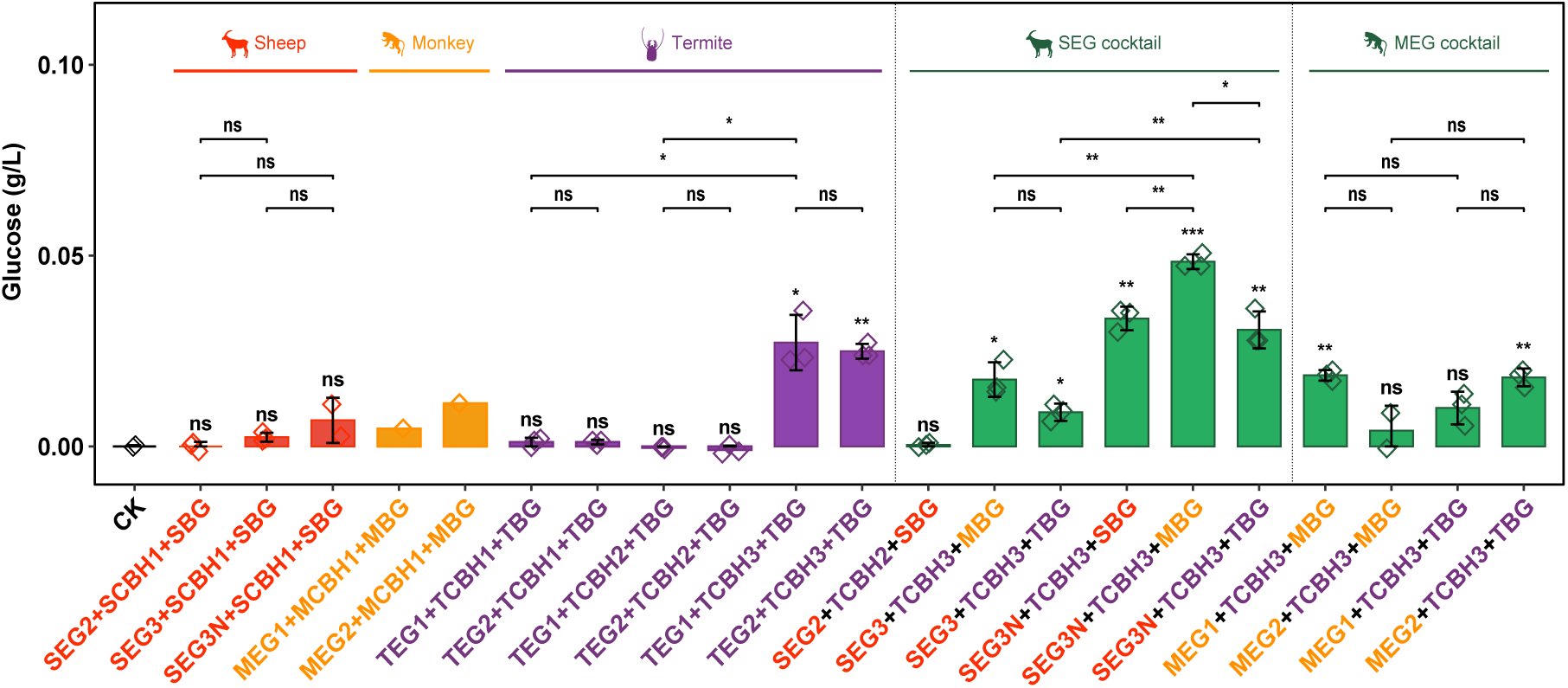
Experimental validation of the cellulose-degrading activities and functional differences. Cellulase cocktail is mixed with microbial-derived endoglucanases (EG), cellobiohydrolases (CBH), and β-glucosidases (BG) that obtained from termite (purple), snub-nosed monkey (orange), and sheep (red), respectively. Enzyme cocktail contain cellulases from different hosts were shown in green color. Diamond shape indicate the biological replicates. Error bars denote the standard deviation (Mean ± SD). Differences in glucose yields were evaluated using a two-tailed Student’s *t*-test. Symbols above individual bars indicate significant differences compared to control group (ns, not significant; *, *p* < 0.05; **, *p* < 0.01; ***, *p* < 0.001).

We next investigated whether chimeric enzyme cocktails assembled from cellulases from different host species also show similar variation in catalytic performance. In line with the host-native cocktails, cross-host enzyme combinations also exhibit obviously variation in cellulose hydrolysis, both between the SEG and MEG groups and among distinct enzyme combinations within each group (**Figure 4** and **Supplementary Table 12**). Within the SEG cocktail group, broadly consistent with the host-native cocktails containing SEG2 and TCBH2, the reconstituted cocktail SEG2+TCBH2+SBG also fails to hydrolyze phosphoric acid-swollen cellulose (PASC) down to reducing sugar. In contrast, cross-host recombinations incorporating higher-activity cellulases (e.g., SEG3N and TCBH3) display increased catalytic performance than their corresponding host-native cocktails (e.g., SEG3N+ SCBH1+SBG and TEG2+TCBH3+TBG). A similar pattern was observed in the MEG cocktail group, where MEG2-containing cocktails performed better in combination with TBG, whereas MEG1 showed better in combination with MBG. Notably, SEG3N is a truncated variant of SEG3 generated by removing three carbohydrate-binding modules (CBMs). Here we show that cocktails containing SEG3N show enhanced PASC hydrolysis in both host-native and cross-host combinations. Together, these results indicate high functional heterogeneity in the catalytic performance of different cellulase combinations.

### Mechanisms underpinning cellulase diversification and symbiotic co-adaptation

The cellulolytic system in host’s tract contains a large number of cellulases that encode by diverse gastrointestinal microbes^28,36^. At the cellulase level, our metagenome analyses reveal high diversity of these microbial-derived cellulases both in protein length and catalytic efficiency (**Supplementary Figure 9**). Phylogenetic inference and PCA further demonstrate that cellulases from diverse host species cluster into congruent clades or clusters according to their CAZyme family affiliation and each family contains numerous high-conserved amino acids (**Figure 5a** and **Supplementary Figures 10-12**). However, PCA based on the conserved domain (sequence-based) and protein 3D structure (topology-based) broadly assign these cellulase families as three functional clusters, with the CBH and EG cellulases mixed as a cluster and BG cellulases separated as two distinct clusters (**Figure 5b**). These attributes indicate that these cellulase families are independently diversified and followed by functional convergence toward to carbohydrate degradation. At the host species level, all the three cellulases (BG, CBH and EG) that harbored in the same host’s gastrointestinal tract tend to show high diversity in terms of the catalytic efficiency, protein sequence and topology (**Supplementary Figures 13-15**). In BG families, for example, microbial-derived cellulases identified from the same host either differ obviously in catalytic efficiency (enzyme activity) or show high diversity in protein sequence and topology. The extensive sequence diversity and modular architectures of these cellulases enable gastrointestinal microbes to efficiently recognize and degrade a broad spectrum of plant polysaccharides.

**Figure 5.**
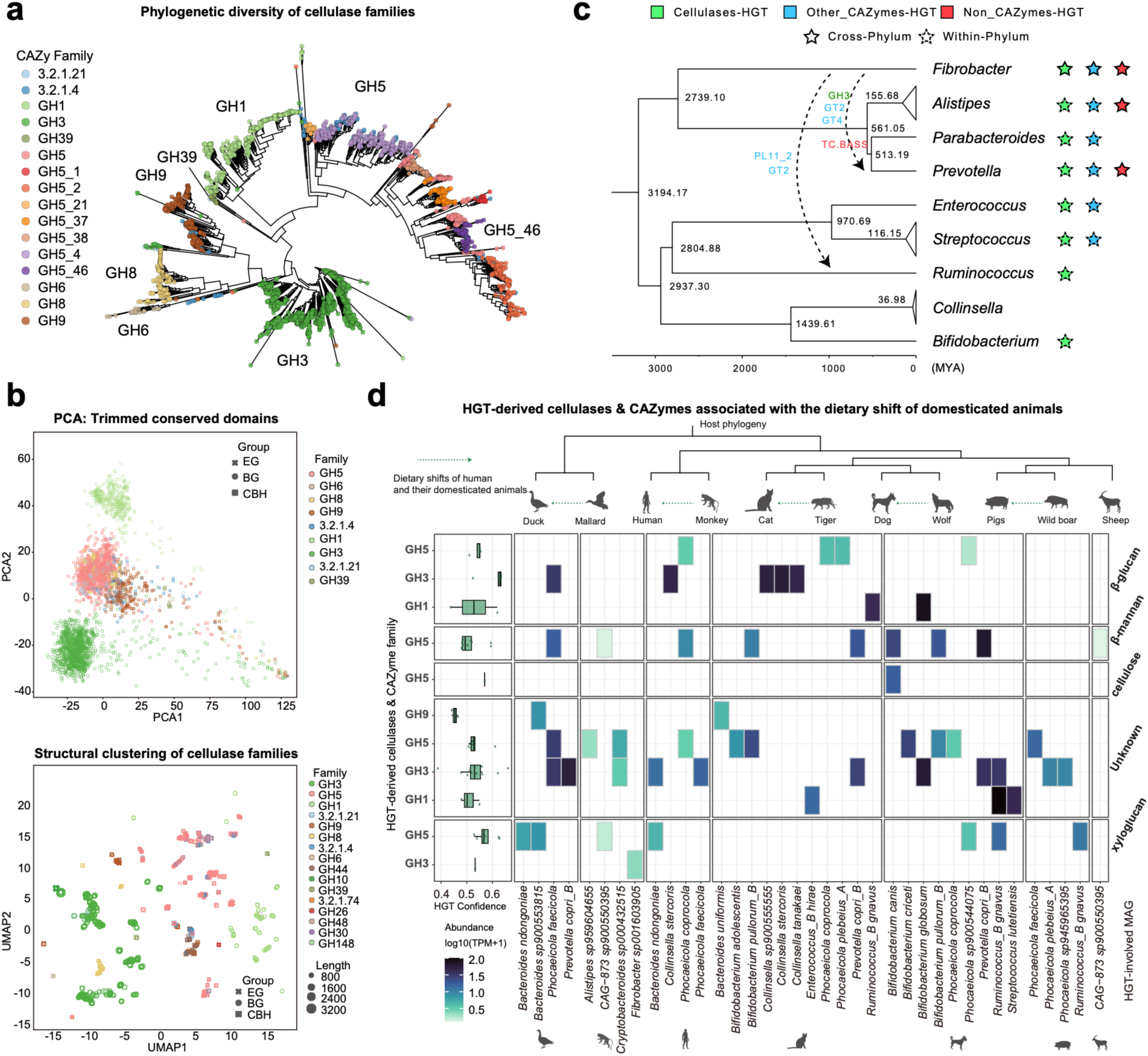
High sequence and protein structure diversity of the microbial-derived cellulase in host’s tract. **(a)** Maximum likelihood tree of the 4,011 representative cellulases based on conserved amino acid domain across the 94 hosts. Each colored circle represents a microbial-derived CAZyme. These CAZyme families are shown with different colors. **(b)** Principal Component Analysis (PCA) of the representative cellulases based on conserved amino acid domain (upper) and protein topology (bottom). Shapes of the cross, circle and square denote the catalytic functional groups of endoglucanases (EG), cellobiohydrolases (CBH), and β-glucosidases (BG), respectively. Pairwise structural similarity matrix based on TM-score was constructed, followed by Uniform Manifold Approximation and Projection (UMAP) analysis to visualize structural clustering in three-dimensional space. Colors of these CAZyme families are the same as the above. **(c)** Horizontal gene transfer (HGT) events identified among the gut microbes. Star symbols designate lineages predominantly driven by inter-phylum HGT or intra-phylum HGT events, respectively. Green, blue and red are the HGT-derived cellulase, non-cellulolytic CAZyme and the other protein. Dashed lines with arrowheads indicate representative and phylogenetically confirmed HGT events across the three categories. Numbers on the left of the nodes are the divergence time. **(d)** Functional analysis of HGT-derived cellulases and CAZymes associated with dietary transition in domesticated animals. The top panel shows the host phylogeny and dietary transitions. The phylogenetic tree illustrates the evolutionary relationships among humans, domesticated animals, and their wild relatives. Green dashed arrows indicate the dietary transitions that occurred during animal domestication. On the bottom, the left panel indicates the box plot of HGT confidence scores. The statistical distribution of HGT events assigned to distinct glycoside hydrolase (GH) families. The median line within each box represents the median HGT confidence score, and the upper and lower edges of the box correspond to the 75% and 25%, respectively. The right panel is a heatmap that reveals HGT-derived cellulases and CAZymes identified in gut microbes of these species. The x-axis denotes the MAGs recovered from each host gut that harbor HGT-derived cellulases and CAZymes. Color intensity indicates the relative abundance of the corresponding genes in the host gut, with values normalized as log₁₀(TPM + 1). White cells indicate that the respective HGT genes were not detected. Substrate specificities of HGT-derived CAZymes are indicated on the right.

We next address mechanisms underpinning the functional diversification and host-gut microbiota symbiosis. One notable mechanism is the frequent HGTs identified among gastrointestinal microbes. Among the 365 high quality MAGs, 1,268 (15.19% of the total cellulase) cellulases, 5,544 (8.66% of the total CAZymes) non-cellulolytic CAZymes and 50,875 (4.86% of the total proteins) other proteins are supposed to be derived through HGTs, respectively (**Supplementary Figure 16** and **Supplementary Table 13**). Enrichment analyses of these HGT-derived proteins identified functional important KEGG pathways, such as the hydrolysis of α- and β-glycans, alcohol dehydrogenase, bile acid symporter and ATP-binding cassette (**Supplementary Figure 16** and **Supplementary Table 14**). Among the 32 MAGs within the genus *Prevotella*, HGT-derived genes (7.46 ± 1.53 % of the total genes) are functionally implicated in carbohydrate metabolism (e.g., the hydrolysis of α- and β-glycans) and bile acid tolerance (e.g., bile acid symporter) (**Figure 5c** and **Supplementary Table 13**), indicating the important contributions of horizontally transferred genes in the niche adaptation of symbiotic microbes to the herbivore gastrointestinal tract. Among these animal hosts, HGT-derived proteins identified in gastrointestinal microbes are also associated with symbiotic co-adaptation (**Supplementary Figure 17** and **Supplementary Table 13**). In human and domesticated animals (e.g., cat, dog and pig), gastrointestinal microbes (e.g., *Phocaeicola* and *Bacteroides*) containing HGT-derived cellulases and other functionally important proteins (e.g., carbon transport and metabolism) are identified across these host’s gastrointestinal tract (**Figure 5d** and **Supplementary Figure 17**). Given that domestication of these host species accompanied with a dietary shift from carnivory to omnivory, the acquisition of cellulases and an expanded repertoire of CAZymes was pivotal for the digestion of otherwise indigestible dietary fiber and carbohydrates.

Functional domain recombination is also a potential mechanism driving functional diversification of cellulase. Among the 3,701 representative cellulases, the repeated recruitment of CBM and other domains is commonly identified across all GH families, particularly those of the families AA9, GH10, GH26, GH9, GH16, GH44 and GH148 (**Figure 6** and **Supplementary Figure 18**). In brief, the majority (86.81%) of these cellulases (e.g., GH1, GH2, GH3 and GH5) contain a catalytic domain of (β/α)_8_ barrel, followed by independent recruitments of CBM or other domains (**Figure 6**). In addition, three cellulase families (GH8, GH9 and GH48) have evolved a novel surface channel on the (α/α)_6_ catalytic barrel, which repeatedly recombined with CBM, CE and other domains. In contrast, cellulases of the GH6 family comprise a (β/α)_7_ catalytic barrel, without the additional recruitment of other domains. It is notable that cellulases shaped by HGT and domain recombination display divergent catalytic activities and substrate specificities (**Supplementary Figure 19**), confirming the critical roles of the two mechanisms in driving functional diversification of cellulolytic enzymes. Among these animal hosts, repeated recruitments of CBM domain are also commonly identified in gastrointestinal microbes, particularly those in shipworm, hippopotamus, and guinea pig (**Supplementary Figure 20**). In particular, recruitments of CBM domain are significantly associated with the host traits (e.g., captivity, diet, and ruminant physiology), with the herbivores containing more recruitments compared to carnivores (Kruskal-Wallis test, *p* value < 0.001) (**Supplementary Figure 20**). Taken together, these observations demonstrate that HGT and functional domain recombination have driven the structural and functional diversification of cellulase throughout the symbiotic co-adaptation between animal hosts and their gut microbiota.

**Figure 6.**
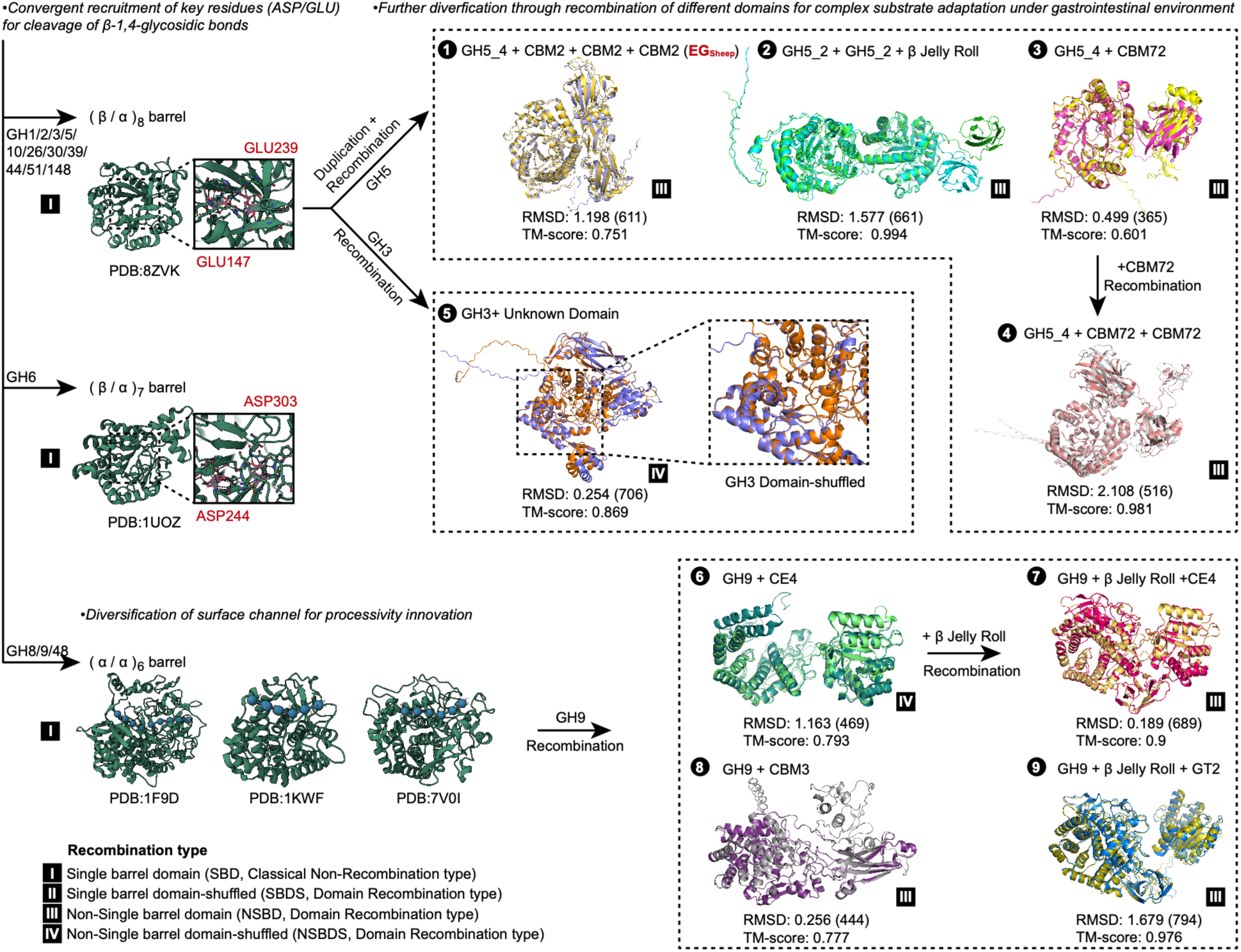
Functional domain recombination and convergent evolution of the key residues of the microbial-derived cellulases. Comparison of the structural topology assign the 3,701 cellulases as three classes. On the top row, 3,213 (86.81% of the total) cellulases that identified from different GH families comprise a (β/α)_8_ barrel and the GLU239/GLU147 residues. Independent recruitment of the CBM and other functional domains increase the structure diversity of this cellulase class. In the middle, 21 (0.57%) cellulases contain a (β/α)_7_ barrel and ASP303/Asp244 residues. At the bottom, 467 (12.62%) cellulases consist of a (α/α)_6_ barrel, respectively. Structural similarities among these cellulases are evaluated using quantify root-mean-square deviation (RMSD) and TM-score. Independent recruitment of CE and other functional domains are identified in this cellulase class. The detail information of 263 protein designated to recombination type II was listed in **Supplementary Table 17**.

## DISCUSSION

The evolution of herbivores represents a symbiotic reciprocal adaptation of the host and gut microbiota^37^. This symbiotic co-adaptation has repeatedly evolved in phylogenetically distinct lineages that profoundly reshaped the structure and functioning of Earth’s ecosystem^8,38^. Here our study surveyed large-scale metagenomes of the gastrointestinal microbiota from 94 hosts covering herbivores, carnivores and omnivores. One notable observation of the cross-host comparison is that the repeated symbiosis of host-gut microbiota has resulted in disparities in both taxonomic composition and microbial load. This host-specific variation in microbial communities can be partially explained by the divergent adaptation of gut microbes to host’s gastrointestinal tract in the process of symbiotic co-evolution. In ruminant, for example, the evolution of the rumen provides new ecological niche to accommodate a larger number of symbiotic microbiota^39^. In addition, species-specific expansion and contraction of the gastrointestinal microbes have also resulted in independent gains and losses of symbiotic microbes in phylogenetically distinct host species. Furthermore, convergent evolution of the gut microbiota emerges frequently across human-domesticated ruminants (e.g., water buffalo, sheep and goat) and other domestic animals (e.g., pig, cat, dog and chicken), possibly due to the shared human-mediated anthropogenic habitats or as a consequence of shared anthropogenic selection pressures^28^. Either of the divergent adaptation or convergent evolution is the potential mechanism caused the disparities in microbial composition and biomass among host species. The symbiotic co-adaptation between herbivores and their gut microbiota confers high evolutionary adaptability on herbivorous hosts, facilitating their successful colonization of diverse ecological niches across the globe.

Microbiota-derived CAZymes mediate the carbohydrate metabolism in host’s gastrointestinal tract, which lays the fundament for the symbiosis of host-gut microbiota^6^. Cross-host comparisons of the CAZyme repertoire dynamics would offer compelling evidence in support of the co-adaptive evolution between animal hosts and their gut symbiotic microbiota. Indeed, our large-scale comparative analyses of metagenomes demonstrate that while convergent recruitment of the carbohydrate-degrading functions results in similar categories of CAZyme families across these animal hosts, dynamic patterns of microbial-derived CAZymes are mainly shaped by the host traits. In ruminant, for example, high compositional diversity and microbial load result in a repertoire of microbial-derived CAZymes, which might confer high capacity for the degradation of plant polysaccharides. In addition, domestic animals (e.g., cat, dog and chicken) also exhibit high compositional diversity and relative abundance of the microbial-derived CAZymes compared to their wild relatives (e.g., lynx, wolf and swan). These observations suggest that symbiotic co-adaptation of the host-gut microbiota not only resulted in host-specific variation in gastrointestinal microbes, but also caused high dynamic of the microbial-derived CAZymes.

The cellulolytic system of symbiotic microbiota contains a rich number of cellulases that hydrolyze structural plant polysaccharides in host’s gastrointestinal tract^28,36^. However, our study shows that the degradation efficiency of cellulose in host’s gastrointestinal tract is mainly governed by a small subset of cellulases. In particular, the difference in cellulose degradation capacity is associated with the host traits, such as diet, evolutionary history and digestive physiology. In line with the theoretical estimation, hydrolysis assays employing both single enzyme and mixed cocktail of three functional cellulases (EG+CBH+BG) confirmed substantial variation in catalytic performance among different celluloses and their combinations. These attributes again suggest that the symbiotic co-adaptation shapes microbial communities and CAZymes diversity in host’s gastrointestinal tract.

Host-specific variations of the microbial communities and CAZymes diversity offer an ideal system to address evolutionary mechanisms underlying the functional diversification of cellulase. The importance of HGT and functional domain recombination in CAZymes diversification has long been discussed, yet mechanisms of cellulase diversification under symbiotic co-adaption of host and gut microbiota remain still unclear^28,40,41^. Here our metagenomic analyses identified frequent HGT events among the gastrointestinal microbes across these animal hosts. Further functional analyses reveal critical contributions of these HGT-derived genes both in the niche adaptation of gastrointestinal microbes to host’s tract and dietary transition from carnivory to omnivory in domesticated animals. Likewise, repeated recruitments of the CBM domain by functional domain recombination offer another avenue to further drive cellulase diversification and digestive ability in host’s gastrointestinal tract. These findings collectively support the hypothesis that the symbiotic co-adaptation not only shaped dynamic pattern of the symbiotic microbiota but also expanded digestive ability of hosts.

### Limitations of the study

Dietary transition to herbivory has emerged independently across phylogenetically distinct animal phyla, typically associated with the convergent recruitment of commensal microbiota^4,5^. Our study demonstrates that functional convergence of the symbiotic gut microbiomes represents a recurrent evolutionary solution for independent transitions to herbivory across the animal tree of life. However, cellulases in the gastrointestinal tract of herbivores (e.g., ruminant herbivores) have diverse evolutionary origins across Bacteria, Archaea, and fungi, and protozoa. Nevertheless, the relatively large genomes of fungi and protozoa make them difficult to assemble and recover from gut metagenomic datasets. Future investigations of herbivore gastrointestinal microbiota with more comprehensive datasets are required to establish more robust evidence.

## METHODS

### Data collection, taxonomic identification and symbiotic history

Large-scale of metagenome analyses were performed based on 212,256 metagenome-assembled genomes (MAGs) that obtained from symbiotic gastrointestinal microbes of 94 representative hosts (**Supplementary Table 1**) (see details in **Supplementary File**). In brief, a total of 201,470 MAGs were obtained from public databases according to the host traits, including one wood-eating animal, 2 domestic carnivores, 5 omnivores, 13 ruminant and 12 non-ruminant herbivores. In addition, 10,786 MAGs were assembled based on shotgun metagenome sequencing of symbiotic gastrointestinal microbes, including 10 wild or captive carnivores, 7 omnivores, 13 ruminant and 26 non-ruminant herbivores. Raw paired-end reads obtained from the same host species were quality-filtered using fastp^42^ (v0.23.4) under the default parameters. Clean reads past the quality control were *de novo* co-assembled using MEGAHIT^43^ (v1.1.3), with a multi-*k*mer strategy (--k-min 29 --k-max 141 --k-step 20 --min-contig-len 500). Assembled contigs were further reconstructed to MAGs using MetaBAT2^44^ (v2.12.1) according to the MetaWRAP^45^ (v1.3.2) pipeline. Quality control of the MAGs was conducted using the program CheckM2^46^ (v1.0.12).

Taxonomic identification of each qualified MAG was systematically determined using GTDB-Tk^47^ (v2.4.1) based on the Genome Taxonomy Database (GTDB, Release r226). The Average Nucleotide Identity (ANI) pre-screening step was bypassed (--skip_ani_screen) to enforce a rigorous phylogenetic placement of all genomes based on the 120 marker genes of Bacteria (bac120) and 53 marker genes of Archaea (ar53). This inference assigned 92,429 MAGs (19,473 non-redundant MAGs) to the species level, 208,602 MAGs to the genus level, and 212,137 MAGs to the family level, respectively (**Supplementary Table 2**). In addition, 1,606 sequencing samples were collected from 94 host species to survey gene abundance (**Supplementary Table 15**). Evolutionary trajectories of the gastrointestinal microbes across host species were inferred based on 81,407 MAGs that contain cellulase encoding genes. Species tree of these microbial species were obtained from public database timetree (http://www.timetree.org/). Ancestral states of the presence and absence for each taxonomic unit were inferred using the ace function within the R package ape^48^ (v5.8.1). A shift from absence to presence was defined as a symbiosis gain event, whereas a shift from presence to absence was defined as a symbiosis loss event. All these gain and loss events were further assigned on the host’s species tree to infer the evolutionary trajectories of gastrointestinal microbes.

### CAZymes annotation, abundant quantity and functional dynamic

Gene structure and functional feature of protein-coding genes were annotated for each MAGs using Prodigal^49^ (v2.6.3) with the single-genome mode (-p single). Statistics of high-throughput data, such as the total sequence counts and cumulative lengths, were systematically aggregated across all MAGs using SeqKit^50^ (v2.3.0). Functional repertories of CAZymes were annotated based on sequence similarity and hidden Markov model using DIAMOND^51^ (v2.1.12), with a stringent *E-value* threshold of 1e^−105^. Abundant quantity of each CAZyme was conducted by aligning short Illumina reads onto the identified CAZyme genes using salmon^52^ (v0.13.1), with quant function (--validateMappings --meta). All these identified CAZymes were further functionally assigned to five groups, including endoglucanases (EG), cellobiohydrolases (CBH), beta-glucosidases (BG), Auxiliary Activity (AA), and carbohydrate-binding modules (CBMs).

Functional dynamic of the CAZymes were surveyed for 39 cellulase-related CAZyme families across all host species, including the density of CAZymes on each MAG and relative abundance of each CAZyme (see in **Supplementary File**). Cross-host comparisons of the CAZymes distribution were performed based on the host traits, such as captivity, diet, evolutionary context, and ruminant physiology. Statistical significances in CAZyme dynamics among host groups were characterized using non-parametric Dunn’s post-hoc tests via the rstatix^53^ (v0.7.2) package, with *p*-value adjusted using the Benjamini-Hochberg (BH) methods. Pairwise functional distances among host species were calculated using the Bray-Curtis dissimilarity metric and ordinated via Principal Coordinate Analysis (PCoA) using the cmdscale function in the vegan^54^ (v2.7.1) package. To evaluate the functional performance and degradation efficiencies of the cellulase systems across diverse hosts, the total degradation efficiency for each host system was simply formulated as Efficiency = TPM × (*k*_cat_/*K*_m_)_cellotetraose_. Enzyme activities of each CAZyme were predicted using CataPro^55^, with cellobiose (C2, PubChem CID439178), cellotetraose (C4, PubChem CID170125), and cellohexaose (C6, PubChem CID168958) specified as alternative target substrates.

### Horizontal gene transfer and functional enrichment

To address the evolutionary contributions of HGTs on the cellulase diversification, the HGT events were strictly constrained on a core dataset of 365 high-quality MAGs (**Supplementary Table 16**) (see in **Supplementary File**). Phylogenetic reconstruction of 17 monophyletic microbial lineages (containing 170 of the 365 MAGs) that were commonly identified among these host species was performed using IQ-TREE^56^ (v2.3.6) under the best-fit model Q.pfam+I+R10. The automated HGTector^57^ (v2.0b3) pipeline was applied to map genome-wide HGT events among different lineages of the prokaryote, with all sequence alignment hits assigned into self (recipient genome), close (closely related lineages), and distal (distantly related potential donors). Candidate HGT genes were formalized and captured via a dual-threshold logical criterion: Distal Score > Min_Distal_cutoffs and Close Score < Max_Close_cutoffs. HGT events identified between prokaryotes and eukaryotes were further validated by aligning the HGT-derived genes onto the ClusteredNR database (last accessed June 2026) using BLASTp^58^, with an *E-value* threshold of 1e-5 and coverage > 70%. All HGT-derived genes were annotated using eggNOG-mapper^59^ (v2.1.13) against the eggNOG database^60^ (v5.0.2) to extract Clusters of Orthologous Groups (COG) categories, Gene Ontology (GO) terms, and Kyoto Encyclopedia of Genes and Genomes (KEGG) pathways. Statistical differences in HGT confidence scores across functional categories were evaluated using a global Kruskal-Wallis test followed by pairwise Wilcoxon rank-sum tests. GO and KEGG enrichment analyses were subsequently performed using the R package clusterProfiler^61^ (v4.10.1) based on hypergeometric tests (BH adjusted *p* < 0.05).

### Cellulase structure and domain recombination

Three-dimensional structural models of 4,011 cellulases were generated using AlphaFold3^62^, and the optimal rank model was obtained for each cellulase. Pairwise structural alignments were conducted via Foldseek^63^ (v10.941cd33) in sensitive mode to construct a structural distance matrix defined as 1 - TM-score. Cellulases with pairwise structural distances ≤0.3 within specific CAZy families and functional groups were extracted into discrete clusters, followed by multiple structural alignments using FoldMason^64^ (v4.dd3c235, easy-msa workflow) to construct structural consensus models. To infer the domain recombination model among these cellulases, only 3,701 high-confidence structures (ranking score > 0.6) were retained. Manual inspection of these 3,701 protein structural models revealed that beyond canonical single-domain architectures, such as the classic (β/α)_8_, (β/α)_7_, and (α/α)_6_ barrels cataloged in the CAZy database^12^. To further validate these structural variations, pairwise structural alignments were performed using Foldseek^63^ (v10.941cd33) in sensitive mode to evaluate TM-scores, and candidate protein pairs were aligned in PyMOL (v3.1.3) to quantify root-mean-square deviation (RMSD) values. This analysis assigned cellulases into four structural categories, namely single barrel domain, single barrel domain-shuffled, non-single barrel domain and non-single barrel domain-shuffled (**Supplementary Table 17**) (see in **Supplementary File**).

## DATA AND CODE AVAILABILITY

Further information and requests for constructs, data availability, or resources should be directed to the lead contact, Lin-Feng Li. The DNA sequences inserted into the plasmids are available in **Supplementary Table 18**. Please contact the lead contact for any other reagent requests. This paper analyzes existing, publicly available data, detail accession numbers and their corresponding literature were listed in **Supplementary Table 1**. All metagenome-assembled genomes (MAGs) used in this study could be obtained or reconstructed locally from the China National GenBank Database (CNGB, https://db.cngb.org/), National Center for Biotechnology Information (NCBI, https://www.ncbi.nlm.nih.gov/), European Nucleotide Archive (ENA, https://www.ebi.ac.uk/ena/), Global Catalogue of Metagenomics (gcMeta, https://gcmeta.wdcm.org/), figshare (https://figshare.com/), Zenodo (https://zenodo.org/) and Edinburgh DataShare database (https://datashare.ed.ac.uk/). This paper does not report original code. Any additional information required to reanalyze the data reported in this paper is available from the lead contact upon request.

## ACKNOWLEDGEMENTS

We thank Profs. Xionglei He, Jianzhong Liu and Jin Niu at Sun Yat-sen University for their suggestions on this project. This study was supported by the National Key Research and Development Program of China (2024YFA0918000) and the Guangdong Basic and Applied Basic Research Foundation (2026A1515010301).

## AUTHOR CONTRIBUTIONS

L.F.L. designed and supervised the project. X.L., Y.X.F, J.Q.L., G.C., J.H.H., J.Q.W. and J.X.W. conducted the experiments and analyzed the data. L.F.L., X.L., Y.X.F, J.Q.L., G.C., J.H.H., J.Q.W. and J.X.W. wrote the manuscript. All authors discussed the results and approved the manuscript.

## DECLARATION OF INTERESTS

The authors declare no competing interests.

## Notes

https://figshare.com/s/d7653975b13eec70ceb0

### Competing Interest Statement

The authors have declared no competing interest.

